# Zero-parameter protein binding energetics from dynamics with SOLARIS

**DOI:** 10.64898/2026.12.18.774847

**Authors:** Wei Xia, Yuzhi Xu, Fanyu Zhao, Zhenjia Gan, Xue Wu, Xintai Zhang, Yingfeng Zhang, John Z. H. Zhang

## Abstract

Deep-learning models resolve complex structures and generate *de novo* binder backbones, yet leave binding free-energy changes (ΔΔ*G*) and solvent pose persistence unresolved.^1–3^ Data-driven scores shrink strong hot spots or conflate monomer stability and conservation with binding, whereas physical methods split between costly alchemical sampling and uncalibrated endpoints. Here we introduce SOLARIS, a zero-parameter physical framework extracting calibrated single- and multi-site ΔΔ*G* landscapes from one short wild-type explicit-solvent ensemble. Dipolar–ionic screening and pre-exponential scaling of electrostatic and Lennard–Jones energies by water’s inverse optical dielectric constant calibrate all residue types, while joint truncation captures non-additive coupling. Across 544 substitutions in 41 soluble and membrane complexes, SOLARIS lowers error across all eight residue classes, outperforms parameter-trained models without shrinkage bias and preserves energetic signs. It outperforms AMBER thermodynamic integration at 55.6-fold lower logged GPU cost, matches 10- and 100-ns FEP+ with 137- to 1,368-fold less molecular dynamics sampling, and resolves 209 multi-site combinations. Across eight whole-domain scans and six *de novo* miniproteins, SOLARIS separates binding from monomer stability, pinpoints germinal-centre-enriched antibody affinity gains and protects exposed hydrophobic anchors. Paired with trajectory pose stability across 92 AlphaFold 3-filtered designs, it nearly doubles binder hit rates across five held-out targets. Pre-exponential continuum calibration of short reference ensembles thus bridges generative design and quantitative thermodynamics for rapid mutational triage.

## Introduction

Protein–protein interactions orchestrate cellular signalling, humoral immunity and therapeutic recognition.^4^ Without altering the global fold, single or coupled interfacial substitutions can abolish binding, rewire partner specificity or drive affinity maturation.^5–7^ Deep-learning predictors such as AlphaFold 2 and AlphaFold 3 resolve the static geometry of biomolecular complexes,^1,2^ and generative models now propose *de novo* binder backbones at scale.^3,8^ Yet structural plausibility neither determines binding free energy (Δ*G*) and mutational shifts (ΔΔ*G*) nor guarantees pose persistence in explicit solvent. Actionable decisions in variant interpretation, immune evolution and binder design require more than ranking or binary classification of disruptive hot spots. They demand both the physical sign and the kcal mol^−1^ magnitude of energetic changes to separate essential anchors from neutral scaffold sites, electrostatically frustrated affinity-gain positions and non-binding designs.

Data-driven predictors aim to bridge this gap rapidly, yet face two structural limitations. Supervised models fitted to literature compilations such as SKEMPI^9,10^ inherit bias toward pre-selected interface sites, compressing extreme ΔΔ*G* values and losing accuracy outside homologous training families.^11^ Zero-shot protein language models and structure-conditioned inverse-folding networks^12,13^ avoid explicit ΔΔ*G* fitting, but their likelihoods encode evolutionary conservation or unbound monomer stability rather than intermolecular recognition.^14,15^ Across whole domains, somatically hypermutated antibodies or *de novo* binders lacking evolutionary histories, these scores fire across buried core and framework residues. They consequently conflate fold integrity with binding, miss partner-specific rewiring on shared scaffolds, and misclassify exposed hydrophobic anchors or repulsive gain-of-affinity sites.

Physics-based free-energy methods evaluate intermolecular forces directly without evolutionary priors, yet remain divided between sampling cost and energetic calibration. Alchemical free-energy perturbation and thermodynamic integration sample explicit intermediate states for every variant, achieving high accuracy on neutral substitutions.^16,17^ Requiring dedicated multi-window trajectories per mutation, however, precludes routine whole-domain or combinatorial scanning, while net-charge and bulky aromatic perturbations remain sensitive to phase-space overlap.^18,19^ Single-trajectory endpoint methods such as molecular mechanics generalised Born surface area (MM/GBSA) instead reuse one wild-type ensemble across all positions.^20–22^ Yet unscreened gas-phase electrostatics, vacuum-cavity dispersion and exponential entropy averaging^23^ distort energy scales across charged and non-charged residues alike, while empirical weight refitting lowers average error largely by underestimating strong hot spots.

Here we introduce SOLARIS, a zero-parameter physical framework that extracts calibrated single- and multi-site binding ΔΔ*G* landscapes from one short wild-type explicit-solvent ensemble. Coupling continuous dipolar–ionic screening with pre-exponential scaling of electrostatic and Lennard–Jones energies by water’s inverse optical dielectric constant calibrates charged, polar, aromatic and hydrophobic substitutions without fitted parameters, while joint side-chain truncation captures non-additive coupling. We evaluate SOLARIS across 52 soluble and membrane complexes—spanning external alchemical benchmarks, 209 multi-site combinations and eight whole-domain deep mutational scans across receptor, signalling, synthetic-scaffold and antibody families—and 92 AlphaFold 3-filtered *de novo* binder designs. Across 544 single substitutions in 41 complexes, SOLARIS lowers error across all eight residue classes and outperforms parameter-trained regression models by avoiding their hot-spot shrinkage bias. On external alchemical benchmarks, it outperforms AMBER thermodynamic integration at 55.6-fold lower logged GPU cost and matches 10- and 100-ns FEP+ accuracy using 137- to 1,368-fold less molecular dynamics sampling. Separating direct interfacial recognition from monomer stability and paired with trajectory pose persistence, SOLARIS guides antibody maturation, miniprotein library design and cross-target binder triage.

## Results

### Single-ensemble alanine scanning

Replacing a charged residue with alanine can pull the predicted binding free energy in opposite directions. Disrupting an interfacial salt bridge removes a favourable electrostatic contact, yet the same substitution can dampen interaction-energy fluctuations and reduce the estimated entropic penalty for binding. To resolve both effects without fitting parameters to mutational binding data, we developed SOLARIS, which estimates binding free-energy changes (ΔΔ*G*) across an entire interface from wild-type simulations alone (Fig. 1a).

**Figure 1.**
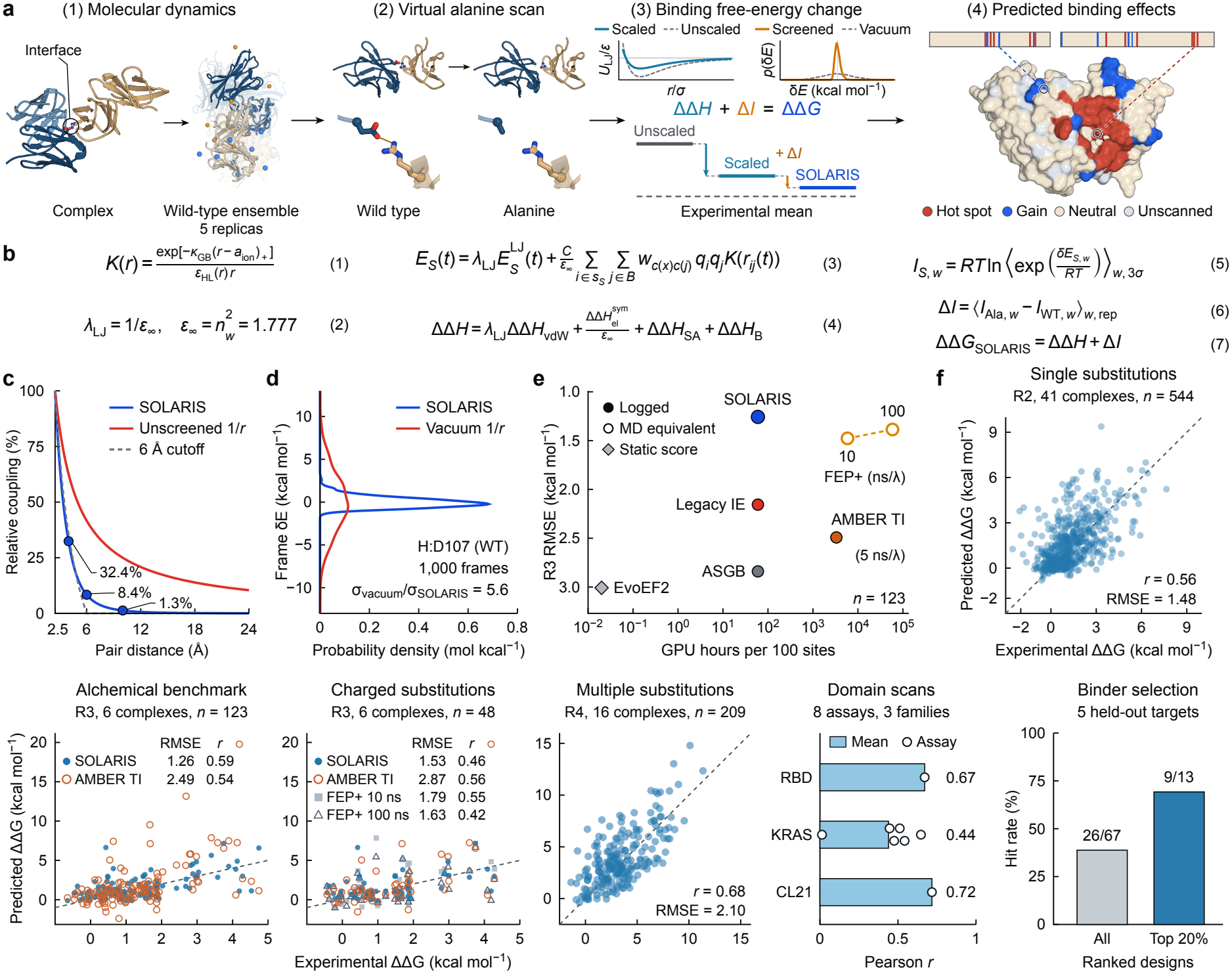
SOLARIS estimates interfacial binding free-energy changes from a single wild-type ensemble. **a**, Virtual alanine scanning on CL21–IgY (PDB 9ODB) ^25^ using five wild-type molecular dynamics replicas (steps 1 and 2). Step 3 combines optically scaled binding enthalpy ΔΔ*H* (left: scaled versus unscaled Lennard–Jones potential *U*_LJ_ /*ε* against reduced separation *r* / σ, with zero-crossing distance σ and unscaled well depth ε) with screened interaction entropy Δ*I* (right: fluctuation density *p* (δ*E*) from **d**); the dashed line marks the experimental mean ΔΔ*G* for R2. Sequence strips and surfaces in step 4 show predicted hot spots (red), affinity gains (blue), other scanned sites (beige) and unscanned residues (grey). **b**, Governing equations (1)–(7). The kernel *K*(*r*) couples distance-dependent dipolar screening *ε*_HL_ (*r*) with ionic damping κ_GB_ beyond 4 Å (*a*_ion_), while optical scaling sets λ_LJ_ = 1/*ε*_∞_ from the refractive index of water *n*_w_ (1, 2). For state *S* (wild type or alanine), *i* ∈ *s*_*S*_ and *j* ∈ *B* index scanned side-chain and partner atoms with Coulomb constant *C* and residue-class weights *w*_*c(x)c(j*)_; surface-area (ΔΔ*H*_SA_) and polar Born (ΔΔ*H*_B_) terms enter ΔΔ*H* with unit coefficients (3, 4). Interaction entropy is averaged per state over 1-ns windows (3σ truncation) and replicas to yield Δ*I* and ΔΔ*G*_SOLARIS_ (5–7). **c**, Electrostatic coupling normalised to its value at 2.5 Å. Circles mark SOLARIS values at 4, 6 and 10 Å. **d**, Interaction-energy fluctuation distributions at heavy-chain Asp107 (H:D107) in CL21–IgY across 1,000 wild-type frames (s.d.: 3.537 kcal mol^−1^, vacuum 1/ *r*; 0.631 kcal mol^−1^, SOLARIS). **e**, Root-mean-square error (RMSE, inverted axis) versus GPU hours per 100 sites for 123 R3 substitutions. Filled circles denote logged GPU time, excluding CPU processing. Open circles denote FEP+ estimates from simulation throughput. The diamond marks the static baseline (EvoEF2). **f**, Predicted and experimental ΔΔ*G* across 52 distinct PDB entries. R2 includes 23 apparent values among 544 single substitutions. Both R3 scatter plots share axis limits (retaining AMBER TI estimates up to 19.78 kcal mol^−1^; 5 ns per λ window). The 48 charged substitutions follow the FEP+ definition (44 at Asp, Glu, Lys or Arg and four at His); 10-ns FEP+ estimates come from the 100-ns trajectories. Nine complexes in R2 account for 132 of 209 R4 combinations. Dashed lines denote equality; labels give sample size *n*, pooled Pearson *r* and RMSE (kcal mol^−1^). Domain scans show individual correlations (circles) and unweighted family means (bars; one RBD, six KRAS and one CL21 assay). Binder selection compares all 67 designs across five held-out targets with the top 20% (*n* = 13).

For each wild-type complex, we ran five explicit-solvent molecular dynamics replicas (5 × 10 ns). In each frame, we modelled virtual alanine variants by truncating one side chain at a time within the identical conformation, summing the binding enthalpy change (ΔΔ*H*) and state-difference interaction entropy (Δ*I*) to yield ΔΔ*G* across every scanned site and map energetic effects onto the protein surface (Fig. 1a).

Because interaction entropy uses an exponential average, large positive energy swings carry disproportionate weight.^23,24^ SOLARIS suppresses fixed-charge salt-bridge fluctuations with a continuous kernel *K* (*r*) coupling dipolar screening to ionic damping beyond 4 Å, reducing coupling to 32.4%, 8.4% and 1.3% of its 2.5 Å value at 4, 6 and 10 Å (Fig. 1b,c). Before exponential averaging, it scales electrostatic and Lennard–Jones energies by water’s inverse optical dielectric constant 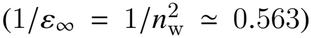—capturing instantaneous electronic polarisability and solvent-refill dispersion without fitted parameters—while keeping surface-area and polar Born terms unscaled (Fig. 1b; Methods).

This pre-exponential damping prevents salt-bridge instabilities from inverting the sign of binding predictions. Across 1,000 wild-type frames at heavy-chain Asp107 (H:D107) of CL21–IgY,^25^ vacuum electrostatics produced wide fluctuations (s.d. 3.537 kcal mol^−1^, Fig. 1d), inflating Δ*I* (−10.60 kcal mol^−1^) enough to overwhelm favourable enthalpy (ΔΔ*H* = +6.21 kcal mol^−1^) and falsely predict stronger binding (ΔΔ*G* = −4.39 kcal mol^−1^). SOLARIS narrowed fluctuations 5.6-fold to 0.631 kcal mol^−1^ (Fig. 1d) and recovered a destabilising shift for Asp107Ala (+3.08 kcal mol^−1^, Supplementary Fig. 11a).

The order of scaling and averaging mattered. Applying 1/*ε*_∞_ post hoc to Δ*I* would retain 56.3% of its magnitude uniformly, whereas scaling energies before exponential averaging retained a median of only 34%–39% across four residue groups (523 sites; Supplementary Fig. 1e). Across 544 single substitutions in 41 complexes (R2), adding optical scaling to screening lowered root-mean-square error (RMSE) from 2.17 to 1.48 kcal mol^−1^ while preserving correlation (*r* = 0.56; Fig. 1f and Supplementary Fig. 1a,c,d). Predictions remained stable across 25 window–threshold combinations (1.41–1.53 kcal mol^−1^) and five non-overlapping 10-ns segments (1.48–1.50 kcal mol^−1^; Supplementary Figs. 2e and 3a).

Reusing one wild-type ensemble across every site places SOLARIS on the cost–accuracy frontier. On an external alchemical benchmark of 123 substitutions across six complexes (R3),^16^ SOLARIS used 73.5 logged GPU hours (plus approximately 476 CPU core-hours for scoring) versus 4,083.7 GPU hours for Hamiltonian replica-exchange thermodynamic integration in AMBER (AMBER TI), while lowering RMSE from 2.49 to 1.26 kcal mol^−1^ (*r* = 0.59 versus 0.54; Fig. 1e,f and Supplementary Fig. 5e,k). Across 52 distinct PDB entries without parameter refitting, the same physical model generalised to 209 multiple substitutions across 16 complexes (R4; *r* = 0.68, RMSE = 2.10 kcal mol^−1^), tracked eight deep mutational scanning assays spanning RBD (*r* = 0.67), six KRAS partners (mean *r* = 0.44) and CL21 (*r* = 0.72), and enriched experimental binders from 38.8% (26/67) to 69.2% (9/13) in the top 20% across five held-out targets (Fig. 1f).

Net-charge substitutions are historically the most error-prone regime in binding free-energy calculations,^16,18^ and errors rose across all methods from the 75 neutral sites to the 48 charged sites in R3 (Fig. 1f and Supplementary Fig. 5i). Even in this charged subset, SOLARIS kept the lowest RMSE across all tested protocols (1.53 kcal mol^−1^, compared with 1.04 kcal mol^−1^ on neutral sites; versus 2.87 kcal mol^−1^ for AMBER TI and 1.79 and 1.63 kcal mol^−1^ for 10-ns and 100-ns FEP+), while maintaining correlation within the alchemical range (*r* = 0.46, compared with 0.42 for 100-ns FEP+, 0.55 for 10-ns FEP+ and 0.56 for AMBER TI; Fig. 1f).

### Binding energetics across 41 interfaces

A lower pooled error can mask uneven performance if improvement is driven by a handful of extreme outliers or by shrinking predictions toward the mean. To test whether optical–dipolar screening improves binding predictions broadly across distinct interface architectures, we examined 544 alanine substitutions in R2 across 40 soluble complexes (521 sites)^10^ and one membrane receptor complex (23 sites; Fig. 2a).^26^ Relative to enthalpy-only Classic ASGB,^27^ SOLARIS reduced pooled RMSE by 44.4% (2.67 to 1.48 kcal mol^−1^; MAE = 1.05 kcal mol^−1^) while raising correlation (Fig. 2a,b). SOLARIS achieved lower RMSE in 39 of 41 complexes versus Classic ASGB (median drop 1.14 kcal mol^−1^, two-sided Wilcoxon *P* = 9.1 × 10^−12^) and in 37 of 41 versus Legacy ASGBIE and Sym-ASGBIE (Fig. 2b and Supplementary Fig. 3e,f). Improvement extended beyond charged residues: SOLARIS gave the lowest RMSE across all eight residue classes, cutting error across 49 arginine sites from 3.80 to 1.82 kcal mol^−1^, though a +1.02 kcal mol^−1^ mean overestimation remained (Supplementary Fig. 3b–d,j). Moreover, in 25-family leave-one-family-out cross-validation across the 521 soluble sites, 1- to 5-parameter regression models lowered average RMSE only by underestimating strong hot spots (ΔΔ*G* > 2.5 kcal mol^−1^; mean bias −1.48 to −1.77 versus −0.58 kcal mol^−1^), trailing zero-parameter SOLARIS in *r* (0.48–0.55 versus 0.56), AUROC (0.76–0.78 versus 0.78), global MCC (0.38–0.44 versus 0.46) and Asp/Glu/Lys MCC (0.27–0.42 versus 0.45; Supplementary Fig. 1e,f).

**Figure 2.**
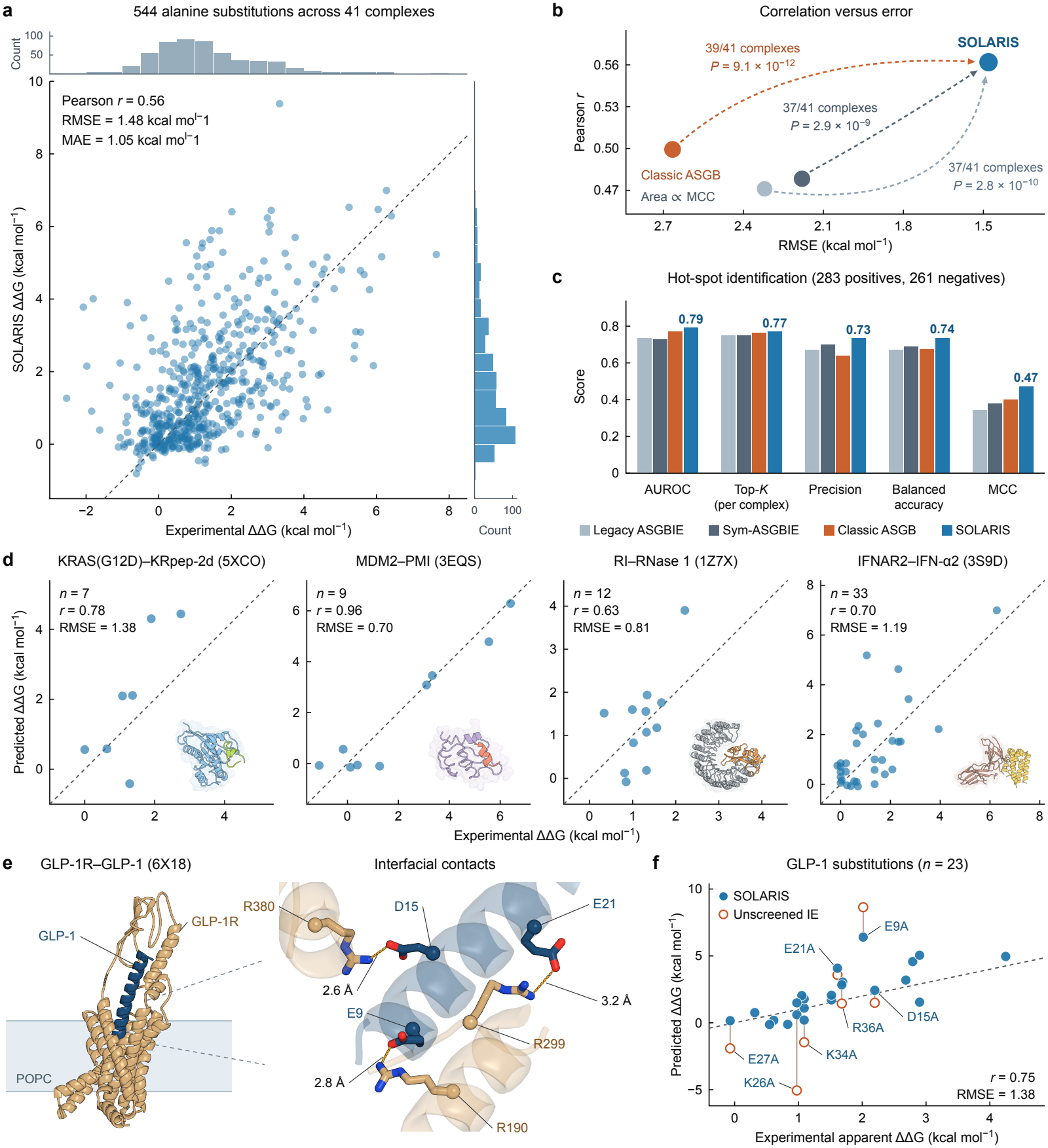
SOLARIS predicts binding free-energy changes and hot spots across 41 soluble and membrane complexes. **a**, Predicted versus experimental ΔΔ*G* for 544 alanine substitutions (R2). Each point represents one substitution. Marginal histograms use bins of 0.5 kcal mol^−1^. Pearson’s *r*, root-mean-square error (RMSE) and mean absolute error (MAE) are pooled across sites. **b**, Pearson’s *r* versus RMSE for four methods. RMSE decreases to the right. Circle area is proportional to the Matthews correlation coefficient (MCC). Arrows point to SOLARIS. Fractions indicate how often SOLARIS gave a lower RMSE than each comparator. *P* values are from two-sided Wilcoxon signed-rank tests on 41 paired RMSEs. **c**, Hot-spot identification (283 positives, 261 negatives). Experimental ΔΔ*G* > 1.0 kcal mol^−1^ defines a hot spot. The same threshold applies to predictions for precision, balanced accuracy and MCC. Top-*K* is recall when the *K* highest predictions are selected per complex, with *K* equal to its experimental hot-spot count. AUROC, area under the receiver operating characteristic curve. Numbers above blue bars denote SOLARIS scores. The key applies to **b** and **c**. **d**, Four complexes from **a**. Axis limits vary. RMSE is in kcal mol^−1^. Two further examples appear in Supplementary Fig. 3g. **e**, GLP-1 (blue) bound to the human GLP-1 receptor (sand) in a POPC bilayer (PDB 6X18). ^28^ The inset gives oxygen–nitrogen distances in the static structure. **f**, Predictions for the 23 GLP-1 substitutions in **a**. Apparent experimental ΔΔ*G* values derive from competition assays with the rat receptor. ^26^ Lines join SOLARIS predictions (blue) to unscreened interaction entropy predictions (open orange circles) at seven charged sites. Statistics cover all 23 SOLARIS predictions. Dashed diagonals in **a, d** and **f** indicate equality.

Accurate energy scales are most useful in interface design when they also identify binding hot spots. Using ΔΔ*G* > 1.0 kcal mol^−1^ to define experimental hot spots (283 of 544 sites), SOLARIS scored highest among the four methods across all five hot-spot metrics (Fig. 2c). Selecting the top *K* predicted sites per complex (*K* matching its experimental hot-spot count) recovered 77% of hot spots, while applying the 1.0 kcal mol^−1^ cutoff to predictions gave 73% precision, AUROC = 0.79 and MCC = 0.47 (weighted within-complex Spearman *ρ* = 0.53; Fig. 2c and Supplementary Fig. 2a,e). Across diverse interfaces—peptide-bound KRAS(G12D)–KRpep-2d (*r* = 0.78), hydrophobic MDM2–PMI (*r* = 0.96, RMSE = 0.70 kcal mol^−1^), electrostatic RI–RNase 1 (RMSE = 0.81 kcal mol^−1^) and IFNAR2–IFN-α2 (*r* = 0.70, RMSE = 1.19 kcal mol^−1^)—SOLARIS preserved order and magnitude (Fig. 2d and Supplementary Fig. 3g).

Yet agreement between predicted and experimental ΔΔ*G* depended on the metric used. KRAS(G12D)–KRpep-2d showed higher Pearson *r* than RI–RNase 1 (0.78 versus 0.63) despite a larger RMSE (1.38 versus 0.81 kcal mol^−1^; Fig. 2d). Likewise, across 125 Asp, Glu and Lys sites (70 hot spots), pooled top-70 ranking favoured SOLARIS over Classic ASGB (53 versus 50), whereas per-complex top-*K* selection reversed this margin (59 versus 61) despite large residual differences (Supplementary Figs. 2b and 3i). Within-complex ranking can thus remain largely unchanged even when absolute energies drift out of scale.

This distinction was particularly evident in R2’s sole membrane system: human GLP-1 bound to its class B GPCR (GLP-1R) in an explicit POPC bilayer (PDB 6X18; Fig. 2e),^28^ where three acidic peptide side chains face receptor arginines across 2.6–3.2 Å distances (Glu9–Arg190, Asp15–Arg380, Glu21–Arg299; Fig. 2e). Evaluated without refitting against rat-receptor apparent ΔΔ*G* values,^26^ SOLARIS achieved *r* = 0.75 and AUROC = 0.96 across all 23 substitutions (Fig. 2f and Supplementary Fig. 4a). Compared with unscreened interaction entropy, SOLARIS halved the 23-site RMSE (2.81 to 1.38 kcal mol^−1^) and cut median absolute error at seven charged sites from 1.97 to 0.88 kcal mol^−1^ (Supplementary Fig. 4a,b). Without refitting to GLP-1R, zero-parameter SOLARIS also matched or surpassed soluble-fitted 1- to 5-parameter models in Spearman *ρ* (0.84 versus 0.81–0.83), AUROC (0.96 versus 0.89–0.95) and MCC (0.79 versus 0.44–0.79; Supplementary Fig. 1f).

Both methods achieved an F1 score of 0.94, yet they predicted opposite effects of Lys26Ala (K26A) on binding. Unscreened interaction entropy predicted a substantial gain in affinity (−5.05 kcal mol^−1^), whereas SOLARIS predicted a modest loss (+0.61 kcal mol^−1^), consistent with the apparent experimental ΔΔ*G* of +0.975 kcal mol^−1^ (Fig. 2f). All three values fell below the 1.0 kcal mol^−1^ hot-spot threshold, leaving this difference invisible to binary classification.

We next asked how accurately SOLARIS reproduced individual mutational effects compared with alchemical free-energy calculations, and whether modelling multiple substitutions jointly could capture deviations from additivity.

### Alchemical parity and coupled sites

Alchemical free-energy calculations sample explicit intermediate states for every substitution and serve as the benchmark for mutational ΔΔ*G* prediction. Across 123 alanine substitutions in six external complexes (R3), SOLARIS (median absolute error 0.68, MAE 0.89, RMSE 1.26 kcal mol^−1^) matched published 10-ns and 100-ns FEP+ predictions^16^ (medians 0.72 and 0.70, RMSE 1.48 and 1.39 kcal mol^−1^; Holm-adjusted paired Wilcoxon *P* = 0.48) and outperformed AMBER26 Hamiltonian replica-exchange thermodynamic integration (AMBER TI, 5 ns per λ window; median 0.87, RMSE 2.49 kcal mol^−1^, *P* = 0.0043; smaller errors on 76 of 123 sites; Fig. 3a and Supplementary Fig. 5a,g,i). Across only six complexes, sign-flip permutation tests were not significant (Supplementary Fig. 5j), though SOLARIS kept the lowest RMSE in all six leave-one-complex-out subsets (Supplementary Fig. 5h).

**Figure 3.**
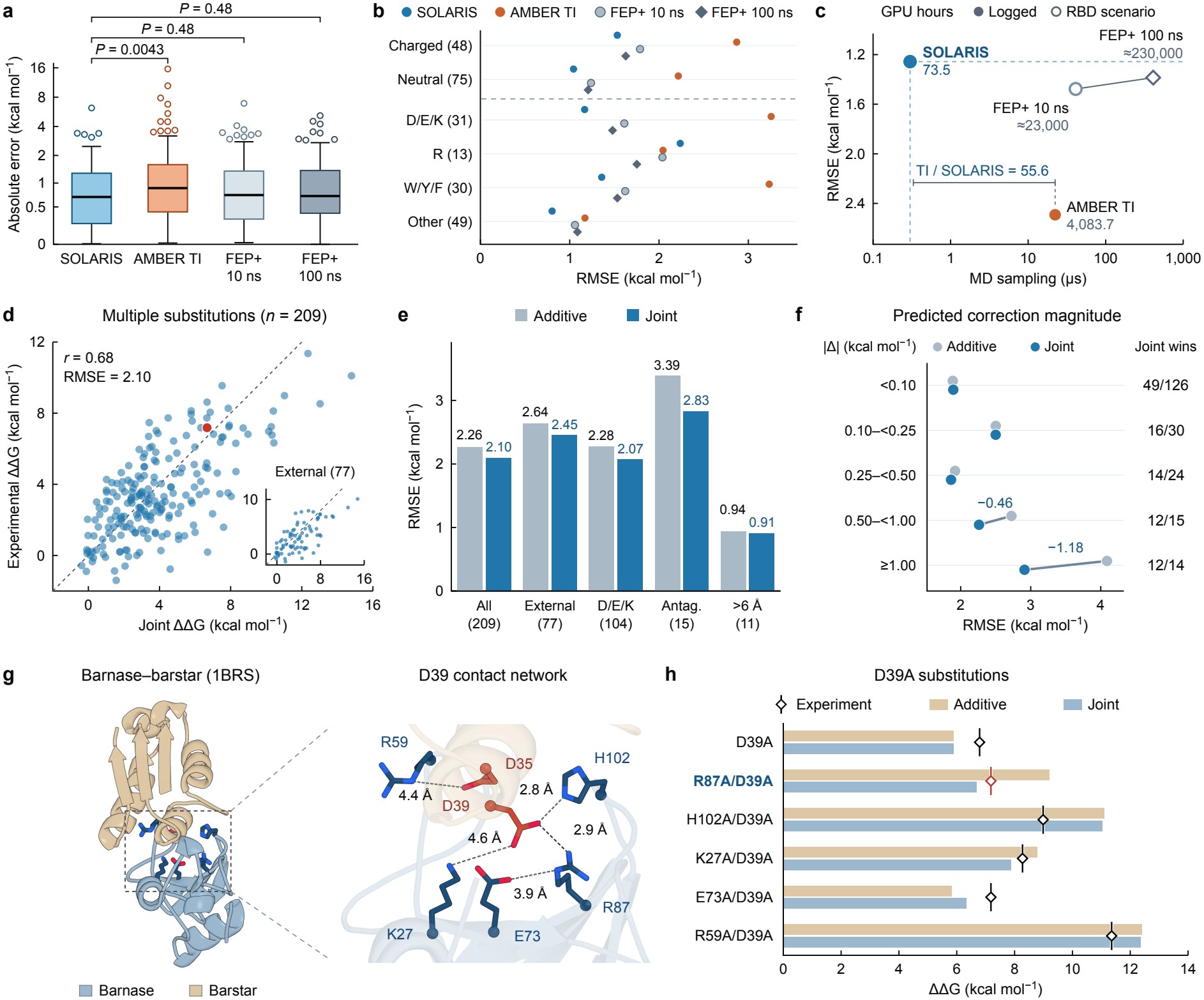
SOLARIS matches alchemical accuracy at lower cost and captures multi-site electrostatic coupling. **a**, Absolute errors in binding ΔΔ*G* for 123 alanine substitutions across six complexes. Boxes span quartiles, centre lines mark medians, whiskers extend to 1.5 interquartile ranges and circles show remaining outliers (inverse hyperbolic sine scale, parameter 0.5 kcal mol^−1^). Brackets give Holm-adjusted two-sided paired Wilcoxon *P* values versus SOLARIS; complex-level sign-flip tests were not significant (Supplementary Fig. 5j). **b**, RMSE by FEP+ charge class (top) and residue group (bottom) across the same 123 sites. Four histidines are classified as charged above and Other below; parentheses give sample sizes. **c**, Total MD sampling versus RMSE (inverted axis). Dashed lines mark SOLARIS, the sole Pareto-optimal point; 95% paired bootstrap intervals for RMSE differences from FEP+ include zero. Numbers by filled symbols show logged GPU hours (SOLARIS also used ∼476 CPU core-hours); open symbols show GPU-hour estimates extrapolated from the reported ACE2–RBD runtime. ^31^ FEP+ durations are per window, with 10-ns predictions derived from 100-ns runs ^16^ (Supplementary Fig. 5k). **d**, Experimental versus joint SOLARIS ΔΔ*G* for 209 combinations in 16 complexes. Inset shows 77 combinations from seven external complexes absent from Fig. 2 (two shared with **a–c**). Red point marks R87A/D39A; dashed lines indicate equality. **e**, Additive and joint RMSE across overlapping subsets: D/E/K (at least one such residue), antagonistic pairs (measured ΔΔ*G* > 2 kcal mol^−1^ below additive experimental sum) and pairs separated by > 6 Å. **f**, RMSE across disjoint bins of |Δ| (absolute difference between joint and additive predictions). Labels mark RMSE change in the two largest bins; counts denote smaller joint error (descriptive comparisons). **g**, Barnase–barstar (PDB 1BRS) with D39 contact-network distances in the wild-type structure. ^29^ **h**, D39A and five double substitutions containing D39A (sand, additive; blue, joint; diamonds, experiment). ^30^ For R87A/D39A, absolute error drops from 2.01 to 0.51 kcal mol^−1^. These five pairs lie outside the 157 combinations with matched single measurements (Supplementary Fig. 6).

Residue-class breakdown explained why explicit alchemical sampling did not consistently beat wild-type screening (Fig. 3b). AMBER TI errors clustered in Trp, Tyr and Phe (RMSE 3.23 versus 1.36 kcal mol^−1^) and Asp, Glu or Lys sites (3.26 versus 1.17 kcal mol^−1^; Supplementary Fig. 5i), where 23 sites with minimum λ overlap < 0.03 reached errors up to 15.59 kcal mol^−1^ (Supplementary Fig. 5b–d). As in R2, 13 arginine sites were the sole class where SOLARIS (2.24 kcal mol^−1^) trailed AMBER TI (2.04) and 100-ns FEP+ (1.75; Fig. 3b). Reusing six wild-type ensembles took 0.30 µs (73.5 GPU hours plus ∼476 CPU core-hours), placing SOLARIS alone on the Pareto frontier—55.6-fold fewer GPU hours than AMBER TI (22.29 µs, 4,083.7 GPU hours) and 137- to 1,368-fold less MD than 10- and 100-ns FEP+ (41.0 and 410.4 µs; Fig. 3c, Supplementary Fig. 5e,f,k).

When co-mutated side chains contact each other, summing single-site predictions double-counts pairwise interactions. Truncating all target side chains simultaneously in the same frames (joint modelling) removes cross-terms and re-evaluates shared fluctuations without extra MD. Across 209 combinations (2–7 substitutions) in 16 complexes (R4), joint SOLARIS correlated at *r* = 0.68 and cut RMSE from 2.26 (additive) to 2.10 kcal mol^−1^ (Fig. 3d,e and Supplementary Fig. 6a,b,d). Gains held in 77 external combinations absent from R2 (2.64 to 2.45 kcal mol^−1^; 45 wins) and 104 Asp, Glu or Lys combinations (2.28 to 2.07), tracking proximity: 11 pairs > 6 Å apart scarcely changed (0.94 versus 0.91), whereas 15 antagonistic pairs (> 2 kcal mol^−1^ below additive experimental sum) fell from 3.39 to 2.83 kcal mol^−1^ (11 wins; Fig. 3e, Supplementary Fig. 6b,c).

Because joint modelling adjusts only energetically coupled sites, the predicted non-additive term (Δ = ΔΔ*G*_joint_ −ΔΔ*G*_additive_) indicates where additivity fails (Fig. 3f). Across disjoint bins of |Δ|, RMSE reduction grew monotonically with predicted coupling: below 0.10 kcal mol^−1^ (126 combinations), joint and additive RMSE matched (1.89 versus 1.89 kcal mol^−1^); at 0.50–< 1.00 kcal mol^−1^ (15 cases), joint modelling cut RMSE by 0.46 kcal mol^−1^ (12 wins); and at |Δ| ≥ 1.00 kcal mol^−1^ (14 cases across nine complexes), it cut RMSE by 1.18 kcal mol^−1^— from 4.09 to 2.91 kcal mol^−1^—improving 12 of 14 cases overall and six of seven external cases (Fig. 3f and Supplementary Fig. 6g). Among 157 combinations with matched single-site data, 24 predicted to couple negatively (Δ ≤ −0.5 kcal mol^−1^) showed median experimental non-additivity of −1.71 kcal mol^−1^, versus −0.13 kcal mol^−1^ for the other 133 (Supplementary Fig. 6e,f).

Barnase–barstar (PDB 1BRS)^29,30^ shows how joint truncation resolves opposite electrostatic couplings within one network (Fig. 3g,h). Barstar Asp39 (D39) contacts barnase Arg87 (2.9 Å), His102 (2.8 Å) and Lys27 (4.6 Å), near Glu73 and a distal Arg59–Asp35 pair (Fig. 3g). At the R87A/D39A salt bridge, adding single predictions double-counted the shared interaction (+9.19 versus experimental +7.18 kcal mol^−1^), whereas joint truncation applied a −2.52 kcal mol^−1^ correction (+6.67 kcal mol^−1^), cutting error from 2.01 to 0.51 kcal mol^−1^ (Fig. 3h). Conversely, at like-charged E73A/D39A, joint truncation shifted the prediction upward by +0.50 kcal mol^−1^ (5.81 to 6.32 kcal mol^−1^, error 1.37 to 0.86), reflecting relief of acidic repulsion; K27A/D39A shifted modestly (error 0.50 to 0.41) and distal R59A/D39A remained additive (12.39 versus 12.35 kcal mol^−1^; Supplementary Fig. 6h). H102A/D39A shifted by only −0.06 kcal mol^−1^ (error 2.10 to 2.04), showing that fixed-backbone joint truncation captures direct electrostatic coupling without modelling mutant structural rearrangement (Fig. 3h).

Reusing one wild-type ensemble thus matches alchemical accuracy across single and coupled substitutions at low computational cost. We next tested SOLARIS across whole-domain deep mutational scans to evaluate whether this physical specificity separates intermolecular binding from monomer stability better than deep-learning predictors.

### Specificity across whole protein domains

Curated mutagenesis benchmarks compile sparse, pre-selected interface residues across heterogeneous assays.^9,10^ Whole-domain deep mutational scanning (DMS) instead profiles entire protein folds uniformly, testing without prior interface knowledge whether predictors can isolate rare binding hot spots from a far larger background of buried core and distal sites. We assembled eight scans (2020–2025; 999 quality-controlled observations, 49 hot spots at ΔΔ*G* > 1 kcal mol^−1^; Fig. 4a) spanning diverse protein architectures and biological recognition modes: cell-surface receptor binding (RBD–ACE2, 6M0J),^32,33^ an intracellular GTPase signalling hub (KRAS) profiled against four physiological effectors or exchange factors (RAF1, PIK3CG, RALGDS and SOS1) alongside two synthetic repeat-protein scaffolds (DARPins K55 and K27),^6^ and adaptive antibody–antigen recognition (post-cutoff CL21–IgY, 9ODB).^7,25^ Across 12 non-SKEMPI predictors (four physics-based, eight zero-shot neural), SOLARIS led whole-domain Pearson *r* under family (0.61 versus 0.58 for Classic ASGB; neural 0.06–0.29) and assay weighting (0.50 versus 0.48; neural 0.10–0.27), topping five of eight assays, recovering 65.9% (27/41) of hot spots at top 10% across seven site-level scans (+9.8 points over Classic ASGB, 56.1%; neural 14.6%–39.0%) and tying first at top 20% (73.2%, 30/41; Fig. 4b, Supplementary Fig. 7e,f).

**Figure 4.**
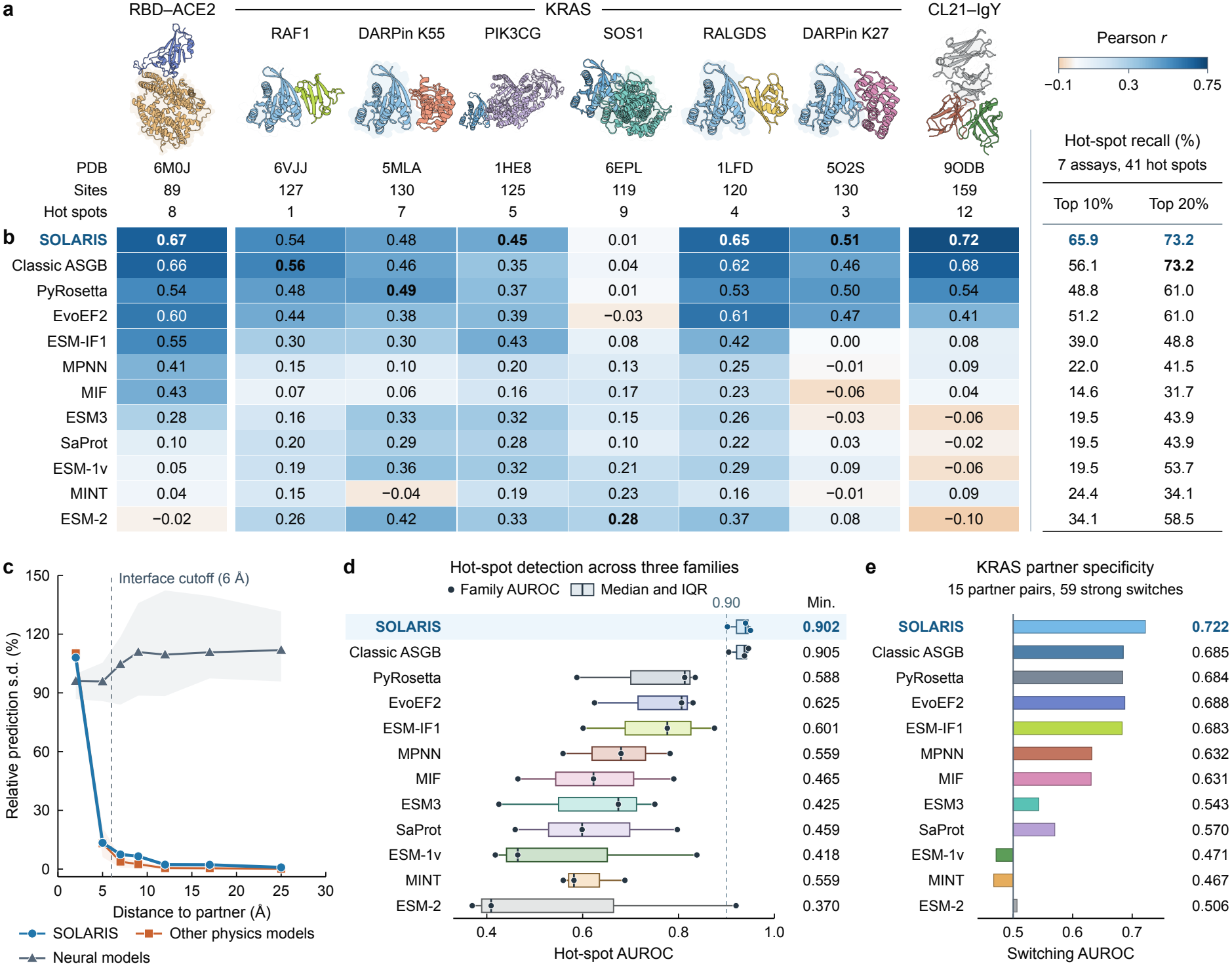
SOLARIS separates interfacial binding from fold stability across eight deep mutational scans. **a**, Structures and assay sizes for three interaction families. The six KRAS complexes share a common orientation. The eight assays comprise 999 site–assay observations passing quality control, including 49 hot spots (experimental ΔΔ*G* > 1 kcal mol^−1^). Positions assayed with different partners contribute once per assay. **b**, Whole-domain Pearson correlations (*r*) between predicted scores and measured binding effects. Methods are ordered by mean *r* across three equally weighted families, with the six KRAS assays averaged first. Comparators exclude methods identified as trained on SKEMPI. Classic ASGB denotes the 1/3/5 variant, PyRosetta uses ref2015 and MPNN denotes ProteinMPNN. The table gives recall among the 41 hot spots in the seven assays with site-level scores (910 observations; RBD–ACE2 contributed aggregate metrics only). We selected the top 10% or 20% of scores in each assay, rounding to the nearest integer and retaining original order for ties; SOLARIS recovered 27 hot spots among 91 selections and 30 among 182. Bold numbers mark the largest value in each column before rounding, including ties. Supplementary Fig. 7e compares family and assay weighting. **c**, Standard deviation of scores in each distance bin as a percentage of the standard deviation at the interface (minimum heavy-atom distance to partner ≤ 6 Å, dashed line). KRAS and CL21–IgY contribute equally. Lines show SOLARIS, the mean of three other physics-based methods (Classic ASGB, PyRosetta and EvoEF2) and the mean of eight neural models; shading spans the range within each group. Twelve of 910 observations lie beyond 30.5 Å. **d**, Hot-spot area under the receiver operating characteristic curve (AUROC) across three interaction families. Each row shows three points for RBD–ACE2 (2020), ^32^ the mean of six KRAS assays (2024) ^6^ and CL21–IgY (released in 2025), ^7,25^ offset vertically where closely spaced. Boxes span the 25th to 75th percentiles (linear interpolation), centre lines indicate medians and whiskers extend to minima and maxima. The right column lists the minimum family AUROC; the dashed line marks 0.90. In **d** and **e**, matched light and dark shades distinguish methods independently of protein identity. **e**, Discrimination of partner-specific effects across 15 pairs of KRAS partners. Of 140 positions passing quality control, 51 lay at the interface of at least one partner in the comparison, yielding 535 comparisons; absolute differences in measured binding effects exceeded 1 kcal mol^−1^ in 59 comparisons. Bars extend from chance (AUROC = 0.5).

Accuracy diverged by structural novelty and binding mechanism rather than model scale. All eight neural models fell near zero on post-cutoff antibody CL21–IgY (*r* = −0.10 to +0.09; AUROC 0.37–0.60) and synthetic DARPin K27 (−0.06 to +0.09), whereas SOLARIS reached *r* = 0.72 (AUROC 0.95) and 0.51 (0.97; Fig. 4b, Supplementary Fig. 7c,f). Only KRAS–SOS1 (6EPL), where four of nine hot spots lay 6.8–12.0 Å away, reversed this pattern: all four single-state physics methods dropped together (*r* = −0.03 to +0.04; AUROC 0.43–0.68), marking the shared limit of rigid-interface scoring under distal coupling (Supplementary Fig. 7c). Although single-sequence ESM-2 led SOS1 (*r* = 0.28), it never saw SOS1—relying on KRAS conservation, a proxy that failed on CL21–IgY (−0.10) and RBD–ACE2 (−0.02; Fig. 4b). Distance profiling explained this whole-domain degradation (Fig. 4c): past 6 Å, SOLARIS dispersion dropped from 108.0% (0–4 Å) to 13.4% (4–6 Å), 7.5% (6–8 Å) and 0.9% (20–30.5 Å; 4.3% distally; 1.8%–4.1% across 6–12 Å cutoffs; Supplementary Figs. 7g,h and 9c), whereas neural models kept 96%–112% variance to 25 Å (97%–139% distally).

Folding controls confirmed that distal variance reflects monomer stability: SOLARIS had near-zero folding correlation on RBD–ACE2 (*ρ* = 0.02) and KRAS (−0.02) while tracking binding across families (*ρ* = 0.24–0.45), whereas 7/8 neural models tracked expression (*ρ* = 0.32–0.44) over binding (0.04–0.22) across 189 CL21–IgY sites (Supplementary Fig. 7b). Along CL21, ESM-IF1 placed its top four picks at framework sites 13.0–23.7 Å from IgY (1/5 hot spots; other seven 0/5), whereas SOLARIS targeted the paratope and hit 5/5 (four in CDRs, including H:D107; Fig. 1d, Supplementary Fig. 8a,b).

Spatial locality alone did not ensure reliable hot-spot detection or calibrated energetics. Only SOLARIS (minimum AUROC 0.902, mean 0.931) and Classic ASGB (0.905, mean 0.929) exceeded 0.90 on all three families, whereas PyRosetta (0.588), EvoEF2 (0.625) and neural models (0.370–0.601) dropped on CL21–IgY (Fig. 4d, Supplementary Fig. 8d)—a lead held across 0.5–2.0 kcal mol^−1^ thresholds (two-family AUROC 0.894–0.949; CL21–IgY 0.949–0.958; Supplementary Fig. 9a,b) and 5%–25% budgets (17–36/41 hot spots; Supplementary Fig. 9d). Unlike Classic ASGB (CL21–IgY RMSE 0.99 versus 0.44 kcal mol^−1^; Supplementary Fig. 8b), SOLARIS gave the lowest family RMSE among kcal mol^−1^ variants (0.44–0.67 versus 0.65–1.27 for ablations; Supplementary Fig. 7a), low distal error across 772 sites (0.21–0.29 versus 0.34–0.56 for Sym-ASGBIE; Supplementary Fig. 8c) and the lowest error on 240 Asp, Glu and Lys sites (0.72 versus 1.49 for Sym-ASGBIE, *P* = 1.15 × 10^−23^, 193/240 wins; enthalpy-only 1.47, *P* = 2.42×10^−5^; legacy 0.81; salt-free unchanged, *P* = 0.459; Supplementary Fig. 7a,d).

Comparing six complexes of one protein removes fold stability and tests partner recognition. Across 15 KRAS pairs (51 sites, 535 comparisons, 59 switches at |ΔΔ*G*_A_ − ΔΔ*G*_B_| > 1 kcal mol^−1^), sequence models sat near chance (ESM-2 0.506, ESM-1v 0.471, MINT 0.467; Fig. 4e). Structure-conditioned neural models recovered partial specificity (ESM-IF1 0.683, ProteinMPNN 0.632, MIF 0.631, SaProt 0.570, ESM3 0.543), nearing Classic ASGB (0.685), PyRosetta (0.684) and EvoEF2 (0.688). SOLARIS led all 12 methods (0.722; Fig. 4e) and ablations (0.689–0.701; Supplementary Fig. 7a), resolving partner rewiring.

Across receptor, signalling, synthetic-scaffold and antibody interfaces, explicit interfacial physics separates direct binding from fold stability and resolves partner rewiring, while marking distal allosteric systems such as KRAS–SOS1 as outside rigid-interface scope. We next tested whether these scores guide antibody maturation and holdout triage of *de novo* designed binders.

### Antibody maturation and binder triage

Identifying disruptive hot spots is only half of interface engineering; design must also pinpoint rare affinity-enhancing substitutions (ΔΔ*G* < 0), protect essential anchors during library diversification and select functional *de novo* binders before synthesis. On post-cutoff CL21–IgY (9ODB), raw yeast-display calls^7^ placed six apparent hot spots across 148 distal rear sites (40% non-interface calls in CL21; 83.8%, 31/37 misfolding artefacts in RBD–ACE2), whereas one wild-type SOLARIS scan gave 0/148 distal false positives (100% interface purity in both; Fig. 5b, Supplementary Fig. 10a,b) and split 159 quality-controlled sites into 11 anchors (> +1.0 kcal mol^−1^), 141 neutral sites and seven frustrated sites (< −0.10 kcal mol^−1^; Fig. 5c). Across 2,558 expression-competent non-alanine variants (958 in RBD–ACE2), 61.6% (53.7%) of mutations at SOLARIS anchors disrupted binding versus 3.3% (8.1%) at neutral sites (intolerance *r* = 0.76 and 0.67; Supplementary Fig. 10c). Conversely, at peripheral light-chain Asp74 (L:D74, −0.21 kcal mol^−1^, 9.9 Å from IgY), an uncompensated carboxylate faces antigen A:D274 (10.9 Å) and A:E309 (13.6 Å; Fig. 5a): all 17 charge-removing or charge-reversing variants enhanced binding (−0.47 to −1.12 kcal mol^−1^), whereas D74E had no effect (−0.005; Supplementary Fig. 10d).

**Figure 5.**
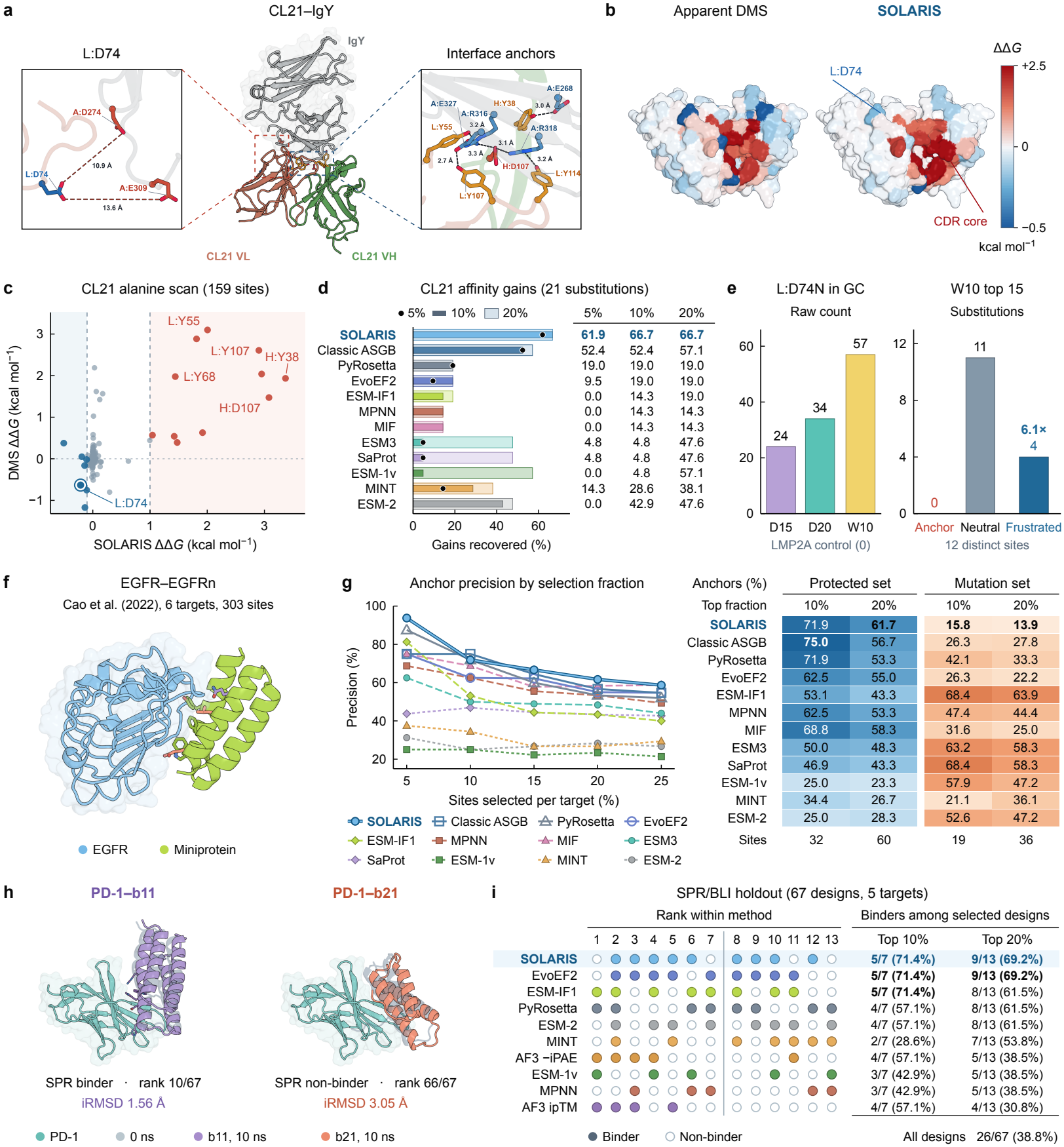
SOLARIS guides antibody affinity maturation, miniprotein design and *de novo* binder selection. **a**, CL21–IgY (PDB 9ODB) and close-ups of L:D74 and the interface. ^25^ **b**, Apparent experimental and SOLARIS alanine-substitution ΔΔ*G* values on the same CL21 surface. **c**, Measured and predicted ΔΔ*G* at 159 sites after quality control; vertical lines mark boundaries between frustrated, neutral and anchor zones at −0.10 and + 1.0 kcal mol^−1^. **d**, Recall of 21 affinity-enhancing substitutions (experimental ΔΔ*G* < −1.0 kcal mol^−1^) at nine sites. Dots, narrow bars and wide bars show fractions recovered among the first 8, 16 and 32 ranked sites (5%, 10% and 20%). Panels **d** and **g** compare the same 12 methods as Fig. 4 (PyRosetta uses ref2015). **e**, L:D74N counts at days 15 and 20 (3,758 and 4,986 germinal-centre cells) and week 10 (W10; LMP2A provides one reference count). Four of the 15 most abundant W10 substitutions (spanning 12 sites) fall in the frustrated zone—a 6.1-fold enrichment over all possible substitutions (133/3,021) or 3.6-fold over observed W10 variants (35/469). **f**, EGFR–EGFRn, one of six complexes from Cao et al. ^34^ **g**, Experimental anchors (89 sites with ΔΔ*G* > 1 kcal mol^−1^ or weak-binding censored values) among sites selected within each target across matched 5%–25% fractions (16, 32, 45, 60 and 75 pooled sites; ESM-IF1 uses archived binding scores). Blue columns show anchor fractions among high-scoring protected sites from 303 positions; orange columns show anchor fractions among low-scoring mutation-set sites from 180 interface positions (≤ 8 Å). Bold marks highest protected-set or lowest mutation-set fractions. **h**, Two PD-1 designs at 0 and 10 ns (interface RMSD averaged over 2–10 ns). **i**, Retrospective SPR/BLI outcomes for 67 designs across five holdout targets, separate from 25 calibration designs. ^8,35^ Each of ten methods ranks the 67 designs independently (filled circles, binders). SOLARIS and EvoEF2 each recover 5/7 binders (top 10%) and 9/13 (top 20%); ESM-IF1 also recovers 5/7. Bold marks tied highest hit rates; boundary ties in **g** and **i** follow supplied order (Supplementary Figs. 10–14).

Ranking all 159 CL21 sites from most frustrated upward, SOLARIS recovered 61.9% (13/21) of strong affinity gains (ΔΔ*G* < −1.0 kcal mol^−1^ across nine sites) in the top 5% (eight sites) and 66.7% (14/21) at top 10%–20%, leading Classic ASGB (52.4%–57.1%), PyRosetta (19.0%), EvoEF2 (9.5%–19.0%) and all eight neural models (0%–14.3% at top 5%, five scoring 0% as evolutionary likelihoods penalise mutating conserved sites despite repulsive antigen electrostatics; Fig. 5d, Supplementary Fig. 11a,b), holding across *K* = 3–20 and a −0.5 kcal mol^−1^ cutoff (102 gains; Supplementary Figs. 11b and 14a). Single-cell sequencing of germinal-centre B cells^7^ (3,758 cells at day 15, 4,986 at day 20 and week-10 counts) mirrored this map: the 11 anchors underwent purifying selection against somatic hypermutation (*P* = 0.0026; LMP2A control *P* = 0.0038; Supplementary Fig. 11c) and gave zero of the 15 top week-10 mutations, whereas the seven frustrated sites captured four winners (H:S57N, H:D28A, L:S109N and L:D74N)—a 6.1-fold enrichment over 3,021 possible substitutions (3.6-fold over week-10 variants), with L:D74N expanding from 24 to 34 to 57 cells (0 in LMP2A; Fig. 5e, Supplementary Fig. 11d).

Modifying *de novo* miniprotein binders poses a dual decision: protecting essential anchors while choosing low-scoring interface sites (≤ 8 Å) safe to mutate. Across 303 sites in six complexes from Cao et al.^34^ (EGFRn, FGFR2, IL-7Rα, InsulinR, TrkA and VirB8; 89 anchors including 50 weak-binding censored sites; Fig. 5f,g, Supplementary Fig. 12d), SOLARIS led hot-spot AUROC (0.761, topping all 12 methods and ablations as the sole method > 0.64 on every target, with lowest kcal mol^−1^ MAE 0.57 versus 0.80 for Classic ASGB; Supplementary Fig. 12a,b), hit 100% precision above +3.0 kcal mol^−1^ (14/14; 13/13 unambiguous; Supplementary Fig. 14e,f) and stayed first across 0.5–2.0 kcal mol^−1^ thresholds and censoring regimes (AUROC 0.792 and 0.710; Supplementary Fig. 14b,g,h).

At the 20% budget, SOLARIS packed 61.7% (37/60, highest) of anchors into the protected set while admitting 13.9% (5/36, lowest; 15.8%, 3/19 at 10%) into the interface mutation set— a +47.8-point separation (+56.1 at 10%, highest across 10%–25%; Fig. 5g, Supplementary Fig. 14c). Conversely, ESM-IF1, SaProt and ESM3 put more anchors into the mutation set (58.3%–68.4%) than the protected set (43.3%–53.1%), as inverse-folding models penalise exposed hydrophobic anchors (54 sites; ESM-IF1 *z* = −0.22 versus +0.90 for SOLARIS) on unbound monomers (Supplementary Fig. 12c).

Finally, we triaged 92 AlphaFold 3-filtered *de novo* designs assayed by SPR or BLI:^8,35^ 25 calibration designs (CD45, IFNAR2) and 67 holdout designs across five unseen targets (PD-1, EGFR, Sas6, DerF7 and BetV1; 26/67 = 38.8% binders; Fig. 5h,i). From calibration to holdout, ProteinMPNN fell from AUROC 0.93 to 0.43, ESM-IF1 from 0.78 to 0.57, and AF3 ipTM and −iPAE from 0.73 to 0.58 and 0.59 (Supplementary Fig. 13a). For PD-1, binder b11 and non-binder b21 both passed AF3 (ipTM 0.87 and 0.83), yet in 10-ns MD b11 held its pose (2–10 ns iRMSD 1.56 Å) with higher anchor density (15.9 versus 13.6 per 1,000 Å^2^), ranking 10/67 while b21 drifted (3.05 Å) to 66/67 (Fig. 5h, Supplementary Fig. 13b). Combining SOLARIS anchor density with −iRMSD (locked without refitting) gave holdout AUROC 0.695 (five-target mean 0.671, beating either term; Supplementary Fig. 13a–c), recovering 5/7 binders (71.4%, tied first) at top 10%, 8/10 (80.0%, *P* = 0.010) at top 15% and 9/13 (69.2%, *P* = 0.024, tied first; AF3 30.8%–38.5%) at top 20% (Fig. 5i, Supplementary Figs. 13d and 14d).

From immune maturation to miniprotein design and *de novo* binder triage, wild-type ensemble physics offers directional, transferable guidance where conservation and folding confidence reach limits.

## Discussion

Single-trajectory endpoint methods and alchemical free-energy calculations have long been viewed as an unavoidable trade-off between throughput and physical rigour.^36,37^ Our results show that the instability of traditional endpoint energetics stems not from reusing a wild-type ensemble, but from passing unscreened fixed-charge fluctuations and vacuum-cavity dispersion through an exponential entropy average.^23^ Coupling continuous short-range dipolar–ionic screening with pre-exponential scaling of electrostatic and Lennard–Jones energies by water’s inverse optical dielectric constant restores electronic polarisability and solvent-refill dispersion before rare energy spikes skew the average. Because polar and dispersive terms are calibrated from bulk physical constants rather than fitted weights, error drops across all eight residue classes without the hot-spot shrinkage bias of parameter-trained regression models. The same zero-parameter Hamiltonian therefore transfers unchanged from soluble interfaces to a lipid-embedded class B GPCR. Evaluating virtual variants within identical wild-type frames also avoids the phase-space overlap bottlenecks that degrade thermodynamic integration on bulky aromatic and net-charge perturbations. As a result, SOLARIS outperforms AMBER thermodynamic integration at 55.6-fold lower logged GPU cost, matches 10- and 100-ns FEP+ accuracy using 137- to 1,368-fold less molecular dynamics sampling, and resolves non-additive electrostatic coupling via joint side-chain truncation.

Across our benchmarks, calibrated kcal mol^−1^ magnitudes exposed physical distinctions that rank correlation and binary hot-spot classification missed. Two models can achieve identical classification scores on an interface while predicting opposite energetic signs for substitutions below a hot-spot threshold, as observed at GLP-1 Lys26Ala. Preserving both sign and scale becomes essential when moving from descriptive hot-spot mapping to affinity maturation and evolutionary interpretation. Partitioning an interface into disruptive anchors, neutral scaffold sites and electrostatically frustrated contacts separates positions needed to maintain complex integrity from positions where charge removal unlocks affinity gains. In CL21–IgY, this physical partition was mirrored *in vivo* by purifying germinal-centre selection against predicted anchors and positive clonal enrichment at frustrated contacts.

Whole-domain mutational scans and *de novo* miniprotein libraries clarify what physical ensembles and sequence- or structure-based likelihoods respectively measure. Zero-shot protein language models and inverse-folding networks encode evolutionary conservation and unbound monomer foldability.^12,13,15^ They therefore detect fold-destabilising core mutations and conserved allosteric networks such as distal sites in KRAS–SOS1,^6^ yet fire across buried framework residues out to 25–30 Å from the binding partner. Without an explicit intermolecular Hamiltonian, monomer-conditioned scores cannot track partner-specific rewiring across a shared signalling hub, score hypermutated antibodies beyond training cutoffs, or recognise exposed hydrophobic side chains on designed monomers as future interfacial anchors. Direct non-bonded forces instead vanish past the 6 Å contact shell, isolating partner recognition from both neural monomer priors and expression-loss artefacts in raw cell-surface display screens.

Rather than replacing multi-window alchemical calculations or definitive biophysical assays, SOLARIS serves as a rapid physical triage layer where exhaustive per-variant sampling is impractical. One 10- to 50-ns wild-type simulation (∼2.5 to 12 GPU hours per complex) profiles an entire domain at alchemical-grade accuracy. This cost–accuracy balance delivers immediate, residue-resolved insight into anchor importance, frustrated contacts and whole-domain mutational tolerance, focusing downstream computation and wet-lab validation on high-value candidates. Within this two-stage workflow, current boundaries reflect deliberate scope choices rather than fundamental limits of single-ensemble physics. Fixed-frame alanine truncation isolates direct interfacial contacts within 6 Å without explicitly sampling mutant backbone relaxation, non-alanine side-chain chemistries or long-range allosteric propagation. Likewise, although we assembled stringently curated benchmarks spanning 52 complexes, 209 multi-site combinations, eight whole-domain scans and 92 SPR- or BLI-tested designs, complex-level statistical power remains bounded by the finite scale of public multi-target datasets. Showing that zero-parameter dipolar–ionic screening and optical dielectric scaling stabilise exponential fluctuation averages provides a physical blueprint for extending single-ensemble ΔΔ*G* prediction to all 19 amino-acid substitutions, local side-chain repacking and coupled protonation shifts.

Generative structure predictors and diffusion models have transformed how candidate complexes and *de novo* binders are proposed,^3,8^ yet static structural confidence and monomer sequence likelihoods saturate once designs pass high-confidence geometric filters. Extracting both interfacial pose persistence and residue-resolved anchor density from a single short explicit-solvent trajectory bridges rapid structural generation and quantitative thermodynamics at minimal simulation cost. Pairing fast wild-type ensemble scans with downstream mutant relaxation, alchemical refinement and focused wet-lab testing establishes a scalable pipeline for antibody maturation, library construction and cross-target binder discovery. More broadly, pre-exponential continuum calibration of short reference ensembles offers a transferable paradigm for mapping mutational free-energy landscapes across protein folding stability, protein–nucleic acid assembly, small-molecule recognition and closed-loop biomolecular engineering.

## Methods

### SOLARIS energy model

SOLARIS estimates the binding free-energy change (ΔΔ*G*) upon mutating one or more interfacial residues to alanine from a single wild-type explicit-solvent molecular dynamics ensemble without fitting empirical weights to mutational binding data (Fig. 1b, equations (1)–(7)). Short-range dipolar saturation and physiological electrolyte damping at interatomic distance *r* are coupled through the continuous screening kernel:

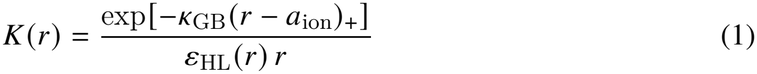

where (*u*)_+_ = max(0, *u*), *a*_ion_ = 4.0 Å is the effective ion-exclusion radius, κ_GB_ = 0.73(0.10806 *I*)^1/2^ = 0.09294 Å^−1^ is the generalised Born (igb = 2) Debye–Hückel screening parameter^38^ at physiological ionic strength *I* = 0.15 M, and

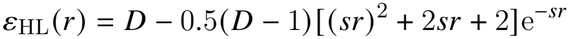

is the untruncated Hingerty–Ramstein–Lavery distance-dependent dielectric function^39,40^ with bulk water permittivity *D* = 78.5 and dipolar slope *s* = 0.16 Å^−1^. Normalised to *r*_0_ = 2.5 Å, the effective electrostatic coupling *K* (*r*)/*K* (*r*_0_) decays smoothly to 32.4%, 8.4% and 1.3% at 4, 6 and 10 Å, respectively. Instantaneous electronic polarisability and solvent-refill dispersion in the vacated side-chain volume are determined from the refractive index of liquid water (*n*_*w*_ = 1.333 at 298.15 K)^41,42^ with zero adjustable parameters:

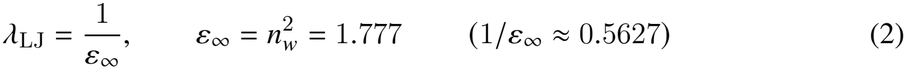

Residues are assigned to eight fixed interior dielectric classes: anionic (Asp, Glu, CYM; *ε*_0_ = 6.0), cationic (Lys, Arg, HIP; *ε*_1_ = 8.0), charged chain termini (*ε*_2_ = 1.5), polar neutral (Ser, Thr, Asn, Gln, Cys; *ε*_3_ = 1.5), aliphatic hydrophobic (Ala, Gly, Val, Leu, Ile, Met, Pro, CYX; *ε*_4_ = 1.0), nonpolar aromatic (Trp, Phe; *ε*_5_ = 1.25), phenolic Tyr (*ε*_6_ = 1.5) and neutral histidine (HID, HIE; *ε*_7_ = 5.0). For a scanned site *x* interacting with partner atom *j* ∈ *B*, pairwise microenvironment weights *w*_*c(x)c(j*)_ are set to 1/3.5 when the scanned wild-type residue carries net charge (*c(x)* ∈ {0, 1}) and to the symmetric geometric-mean weight [*ε*_*c(x)*_ *ε*_*c(j*)_]^−1/2^ otherwise. In each wild-type trajectory frame *t*, the virtual alanine state (*S* = Ala, versus wild-type *S* = WT) is constructed *in situ* by truncating side-chain atoms beyond C*β*, rescaling C*β–*H*β* bond lengths and assigning AMBER ff19SB alanine partial charges^43^ without altering remaining atomic coordinates; glycine, alanine and proline sites are not scanned unless explicitly present in an external benchmark table.

The optically scaled and screened intermolecular energy of state *S* is:

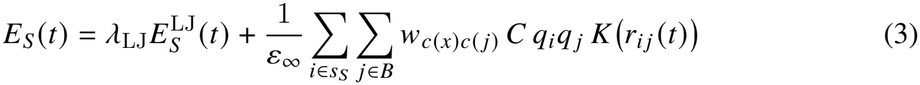

where *s*_*S*_ indexes scanned side-chain atoms in state *S, B* indexes binding-partner atoms, *q*_*i*_ and *q* _*j*_ are partial charges, and *C* = 332.0522 kcal Å mol^−1^ *e*^*−*2^. For multi-site combinations comprising *M* co-mutated positions (*M* = 2–7), joint modelling replaces *s*_*S*_ with the union of all co-mutated side chains within the same frame, removing double-counted pairwise cross-terms and re-evaluating shared fluctuations without extra simulation.

The binding enthalpy change combines optically scaled van der Waals (ΔΔ*H*_vdW_) and symmetric generalised Born electrostatic 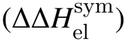 differences with unscaled nonpolar surface-area (ΔΔ*H*_SA_) and polar Born radius-shift (ΔΔ*H*_B_) solvation terms:

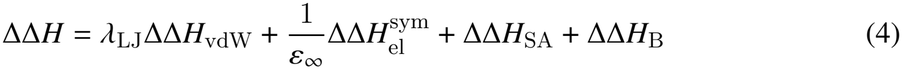

Generalised Born terms use the Onufriev–Bashford–Case model^44^ (igb = 2, mbondi2 radii, 0.15 M monovalent salt, dielectric offset 0.09 Å), and ΔΔ*H*_SA_ uses the LCPO solvent-accessible surface area^45^ (gbsa = 1, surface tension *γ* = 0.0072 kcal mol^−1^ Å^−2^) evaluated strictly from separated-chain burial ΔSASA = SASA(*A)* + SASA(*B*) − SASA(*AB*). Each replica trajectory is divided into non-overlapping 1.0-ns windows *w*. Within window *w* and state *S*, fluctuations δ*E*_*S,w*_ (*t)* = *E*_*S*_ (*t)* −*⟨E*_*S*_*⟩*_*w*_ are mean-centred independently, frames exceeding |δ*E*_*S,w*_ (*t)* | > 3σ_*w,S*_ (σ_*w,S*_ denoting the population standard deviation in window *w)* are excluded, and state-difference interaction entropy^21,24^ is averaged across windows and replicas:

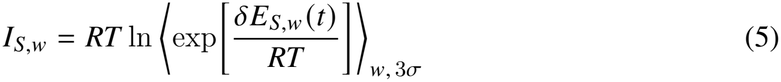

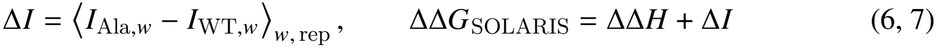

Positive ΔΔ*G*_SOLARIS_ values denote destabilisation of binding upon alanine substitution. Numerical parity between the frozen standalone scanner (*T* = 298.15 K, *RT* = 0.5925 kcal mol^−1^) and upstream tensor scripts (*T* = 300 K, *RT* = 0.5962 kcal mol^−1^) was verified to max|Δ*I*| = 5.0 × 10^−5^ kcal mol^−1^.

### Molecular dynamics in explicit solvent

Crystal or cryo-electron microscopy structures of all soluble protein complexes were standardised by auditing chain boundaries, disulfide cross-links (CYX) and local hydrogen-bond-assigned histidine tautomer and protonation states (HID, HIE or HIP). Soluble complexes were parameterised with the AMBER ff19SB protein force field^43^ and solvated in an explicit four-point OPC water box^46^ with 0.15 M NaCl plus neutralising counterions. For the class B G-protein-coupled receptor complex GLP-1–GLP-1R (PDB 6X18),^28^ the human receptor–peptide complex was embedded in an explicit 1-palmitoyl-2-oleoyl-*sn*-glycero-3-phosphocholine (POPC) lipid bilayer parameterised with Lipid21,^47^ ff19SB and OPC water at 0.15 M NaCl. After energy minimisation, heavy-atom-restrained heating and equilibration, five independent explicit-solvent production replicas (5 × 10 ns per complex; 50 ns total wild-type sampling) were integrated with AMBER (pmemd.cuda)^48^ under periodic boundary conditions using particle-mesh Ewald long-range electrostatics^49^ and SHAKE hydrogen-bond constraints,^50^ saving dry solute coordinates every 5 ps (2,000 frames per 10-ns replica; 1,000 frames at 1-ps spacing for the 1-ns single-window fluctuation distribution at CL21 heavy-chain Asp107 in Fig. 1d). Across the 40 soluble R2 complexes, 5 × 50 ns trajectories (10,000 frames per replica at 5-ps spacing) were recorded to test temporal stationarity across five disjoint 10-ns windows and replica convergence from one to five replicas (Supplementary Fig. 3a,h); all standard benchmarks used the 5 × 10 ns ensemble. For the 92 *de novo* binder complexes, interfacial pose persistence (iRMSD) was computed by superposing initial-interface heavy backbone atoms (N, Cα, C, O within 10 Å of the partner at 0 ns) onto the target interface backbone and averaging binder interface backbone RMSD over 2–10 ns across the five 10-ns replicas.

### Curated mutational benchmarks (R2–R4)

Across single-site, multi-site and whole-domain cohorts, wild-type simulations covered 52 distinct PDB entries. The single-substitution benchmark R2 (41 complexes, 544 X → Ala substitutions) combined 521 experimental binding ΔΔ*G* measurements across 40 soluble complexes partitioned into 25 homologous structural families^10^ with 23 alanine substitutions across human GLP-1 bound to GLP-1R (6X18); apparent experimental ΔΔ*G* values for GLP-1 were computed as *RT* ln(IC_50,mut_/IC_50,WT_) from competitive receptor-binding assays in rat GLP-1R^26^ (wild-type IC_50_ = 0.27 nM). Experimental hot spots were defined by ΔΔ*G* > 1.0 kcal mol^−1^ (283 of 544 sites overall; 16 of 23 in GLP-1R). The external alchemical benchmark R3 (six complexes absent from R2: 1DVF [24], 1IAR [12], 1JRH [28], 1KTZ [14], 1OGA [20] and 1VFB [25]; 123 X → Ala substitutions, 61 hot spots) was matched to the published FEP+ protein–protein benchmark,^16^ retaining all 123 alanine substitutions with resolved atomic coordinates out of 128 alanine entries (excluding four entries lacking coordinates in 5EO9/6NRQ and one glycine entry 1JRH:I:G50A). Following the published FEP+ perturbation classification, 75 substitutions were neutral and 48 were net-charge-changing (44 at Asp, Glu, Lys or Arg and four at His; the four histidines are grouped under Other in chemical residue-group breakdowns).

The combinatorial multi-site benchmark R4 (16 complexes, 209 multi-alanine combinations of 2–7 substitutions) comprised 132 combinations from nine complexes shared with R2 and 77 external combinations from seven complexes absent from R2 (25 across two complexes shared with R3 and 52 across five additional complexes). Experimental non-additivity (combined ΔΔ*G* minus the sum of single-substitution ΔΔ*G* values) was analysed across the 157 combinations (14 complexes) possessing matched single-substitution measurements in the same complex, including 15 antagonistic combinations (experimental non-additivity < − 2.0 kcal mol^−1^) and 11 distal combinations with maximum inter-site distance >6 Å (seven with matched singles). Twenty-four double alanine substitutions in barnase–barstar (PDB 1BRS),^29,30^ including five D39A-containing pairs outside the 157 matched-single subset, were evaluated to compare joint and additive electrostatic network predictions (Fig. 3g,h and Supplementary Fig. 6h).

### Alchemical calculations and costs

Open-source alchemical free-energy calculations on all 123 R3 substitutions (246 bound and unbound legs; 4,008 production λ windows) were executed with GPU-accelerated Hamiltonian replica-exchange thermodynamic integration in AMBER 26.0.0^17^ (AMBER TI; pmemd.cuda_SPFP.MPI -rem 3, ff19SB + OPC + 0.15 M NaCl) using the quintic smoothstep softcore potential SSC(2)^51,52^ (α_sc_ = 0.5, *β*_*s*c_ = 1.0, gti_add_sc = 5, gti_scale_beta = 1). AMBER TI used 12 λ windows per leg for 79 substitutions, including four classified as net-charge-changing in the FEP+ benchmark. The remaining 44 substitutions used 24 λ windows per leg with a co-alchemical solvent counterion^53^ held distal to the solute by a 1.0 kcal mol^−1^ Å^−2^ harmonic positional restraint to preserve box neutrality across all λ states. Each of the 246 legs underwent 1.0 ns of NPT equilibration. Each window then underwent 0.5 ns of sequential seeding and 5.0 ns of Hamiltonian replica-exchange production,^54^ with exchange attempts every 0.4 ps. Preparation totalled 2.25 µs (0.246 µs of equilibration and 2.004 µs of seeding). Production across 4,008 windows added 20.04 µs, bringing the total explicit-solvent MD time to 22.29 µs. Cross-state potential energy matrices from 1 to 5 ns of each window were solved with a strictly converged convex MBAR estimator^55^ (damped Newton–Raphson gradient norm <10^−11^), and phase-space overlap was diagnosed by the minimum nearest-neighbour MBAR overlap matrix element *O*_min_ across bound and unbound legs (23 sites had *O*_min_ < 0.03, a subset of 48 sites below 0.05; Supplementary Fig. 5c).

Published 10-ns and 100-ns per-window FEP+ predictions on the same 123 sites were taken from Sampson et al.,^16^ where 10-ns estimates were subsampled from the 100-ns trajectories across 2 × (75 × 12 + 48 × 24) = 4,104 windows (41.04 and 410.40 µs alternative cumulative MD budgets, not summed). Logged local compute allocations on R3 were 73.51 GPU hours (0.30 µs shared wild-type production across 6 × 5 × 10 ns, plus approximately 476.3 CPU core-hours for post-processing) for SOLARIS versus 4,083.73 logged GPU hours across 246 legs for AMBER TI (55.6-fold GPU-hour ratio). Because that study did not report wall-clock GPU hours, two illustrative FEP+ GPU-hour scenarios were tabulated in Fig. 3c and Supplementary Fig. 5k without claiming measured speedups: applying local AMBER TI throughput (0.1832 GPU hours per ns; ∼ 7,500 and ∼ 75,000 GPU hours) and scaling from the longest 100-ns charged ACE2– RBD case in Sergeeva et al.^31^ (approximately 14 days across eight GPUs for 4,800 ns = 0.56 GPU hours per ns; ∼ 23,000 and ∼ 230,000 GPU hours).

### Ablations and regression baselines

On the identical R2 wild-type trajectories, SOLARIS was compared against enthalpy-only Classic ASGB (1/3/5)^27^ (assigning interior dielectric constants 1, 3 and 5 to nonpolar, polar and charged residue classes without optical scaling or interaction entropy), Legacy ASGBIE^21,56^ (asymmetric residue dielectrics with unscreened interaction entropy), Sym-ASGBIE (symmetric eight-class dielectrics without optical scaling), 22 electrostatic screening kernels at fixed optical scaling, separate versus joint optical scaling of van der Waals and electrostatic components, post-hoc scaling of Δ*I* by 1/*ε*_∞_ versus pre-exponential energy scaling, second-order Gaussian cumulant (SOLARIS-C2) and salt-free (κ_GB_ = 0) variants, 25 window-length (0.25–5.0 ns) by clipping-threshold (2σ to unclipped) combinations, continuous sweeps of *s* and charged-site weighting, and 120 random trials perturbing all eight residue-class dielectric constants by up to ±20% (Supplementary Figs. 1–3). To test whether empirical parameter fitting outperforms zero-parameter physical calibration, 1- to 5-parameter linear regression models rescaling total predictions or reweighting individual endpoint energy terms (ΔΔ*H*_vdW_, ΔΔ*H*_el_, ΔΔ*H*_SA_, ΔΔ*H*_B_ and Δ*I*) were trained across the 521 soluble R2 sites using leave-one-family-out cross-validation (LOFO-CV) across all 25 structural families, evaluated for hot-spot compression on 103 strong experimental hot spots (ΔΔ*G* > 2.5 kcal mol^−1^) and applied without refitting to the 23 membrane GLP-1R substitutions (Supplementary Fig. 1e,f).

### Whole-domain mutational scans

Eight whole-domain deep mutational scanning (DMS) binding assays spanning three structurally and biologically distinct interaction families (999 quality-controlled site–assay observations; 49 experimental hot spots at ΔΔ*G* > 1.0 kcal mol^−1^) were evaluated from 5 × 10 ns wild-type ensembles. First, ectodomain receptor recognition in RBD–ACE2 (PDB 6M0J)^32,33^ comprised 89 quality-controlled positions (159 paired binding and expression positions prior to filtering); in accordance with biosecurity governance, 6M0J comparisons were retained strictly as pre-computed aggregate summary statistics (*r, ρ*, AUROC, RMSE and distance-dispersion ratios) with no residue-level coordinates or single-variant scores exported, so seven-assay pooled hot-spot recall tables cover the 910 site-level observations (41 hot spots) from KRAS and CL21–IgY (Fig. 4b and Supplementary Fig. 7e). Second, the intracellular GTPase signalling hub KRAS across six partners^6^ comprised 751 quality-controlled site–assay observations across 140 unique KRAS positions bound to four physiological partners (RAF1, PIK3CG, RALGDS and the allosteric nucleotide-exchange factor SOS1, PDB 6EPL) and two synthetic DARPin scaffolds (K27 and K55). Partner-specific rewiring was evaluated across all 15 partner pairs at the 51 KRAS positions located within 6 Å of at least one partner in the pair (535 comparisons; 59 differential switches with |ΔΔΔ*G*_exp_| > 1.0 kcal mol^−1^; Fig. 4e). Third, in the post-cutoff adaptive antibody CL21–IgY (PDB 9ODB),^7,25^ eight somatic substitutions in the affinity-matured cryo-EM structure were reverted *in silico* to reconstruct the unmutated ancestor clone 2.1 (218/218 V_H_ + V_L_ sequence identity verified), yielding 189 scanned positions (99 heavy-chain, 90 light-chain) and 159 quality-controlled positions (12 experimental hot spots; 32 interface sites ≤6 Å from IgY). Full pre-filter scans (189 CL21 sites including 148 distal rear sites >6 Å, alongside aggregate RBD–ACE2 summaries) were used to quantify non-interface false-positive calls (Fig. 5b and Supplementary Fig. 10a,b), and expression-competent non-alanine variants (ΔExpr ≥ −0.5; 2,558 substitutions in CL21 and 958 in RBD–ACE2) were used to quantify site-level mutational intolerance (ΔΔ*G*_exp_ > 1.0 kcal mol^−1^; Supplementary Fig. 10c).

Primary cross-family summaries weighted RBD–ACE2, the six-assay KRAS mean and CL21–IgY equally (one-third each), with equal one-eighth assay weighting reported in Supplementary Fig. 7e. Minimum heavy-atom distance from each wild-type residue to the binding partner partitioned 898 observations within 30.5 Å (12 of 910 lay beyond 30.5 Å) into seven bins (0–4, 4–6, 6–8, 8–10, 10–14, 14–20 and 20–30.5 Å; intervals excluding lower and including upper bounds), expressing the score standard deviation in each bin as a percentage of the interface (≤6 Å) standard deviation per assay before averaging equally across KRAS and CL21–IgY (Fig. 4c and Supplementary Figs. 7g,h and 9c). Spearman correlations against parallel folding abundance (KRAS) or cell-surface expression (RBD–ACE2, CL21–IgY) were evaluated across all paired observations (751, 159 and 189 sites, respectively; Supplementary Fig. 7b).

### Empirical and zero-shot neural models

To prevent supervised mutational training leakage in Figs. 4 and 5, all predictors trained or regression-fitted on SKEMPI binding ΔΔ*G* labels were excluded, leaving 12 methods for comparison (four physics or empirical energy methods and eight zero-shot neural models). Alongside SOLARIS and Classic ASGB (1/3/5), PyRosetta used the ref2015 score function^57,58^ (FastRelax for one cycle with input side-chain rotamers included, followed by 8 Å PackRotamersMover repacking and 8 Å side-chain MinMover minimisation upon alanine mutation) and EvoEF2^59^ used sequential BuildMutant and ComputeBinding scoring. The eight neural baselines used for zero-shot mutation scoring comprised five structure-conditioned or multimodal models evaluated with full complex coordinates—ESM-IF1^13^ (esm_if1_gvp4_t16_142M_UR50; for Cao et al. miniproteins^34^ in Fig. 5g and Supplementary Fig. 12, archived ESM-IF1 binding scores were retained for benchmark parity alongside complex-conditioned sensitivity checks), ProteinMPNN^60^ (v_48_020), MIF^61^ (complex Δlogit), ESM3^62^ (esm3-sm-open-v1, 1.4B parameters) and SaProt^63^ (SaProt_650M_AF2 combining Foldseek 3Di structural tokens^64^ with sequence)—and three sequence or interaction language models: ESM-1v^12^ (esm1v_t33_650M_UR90S), ESM-2^65^ (esm2_t33_650M_UR50D) and the multi-chain interaction language model MINT^66^ (mint_650M interfacial log-likelihood difference for mutational scans and a symmetric interaction probability head trained on the Bernett dataset^66,67^ for whole-complex binder ranking). All log-likelihood ratios and native scores were sign-aligned so that higher positive values denote stronger predicted loss of binding upon alanine substitution.

### Antibody and miniprotein analyses

Across the 159 quality-controlled positions of CL21–IgY, SOLARIS partitioned sites into predicted anchors (ΔΔ*G* > +1.0 kcal mol^−1^, 11 sites), neutral scaffold positions (−0.10 to +1.0 kcal mol^−1^, 141 sites) and electrostatically frustrated positions (ΔΔ*G* < −0.10 kcal mol^−1^, seven sites; Fig. 5c). Ranking all 159 positions from most negative score upward quantified the recall of strong experimental affinity-enhancing substitutions (ΔΔ*G*_exp_ < −1.0 kcal mol^−1^, 21 substitutions across nine sites; sensitivity threshold <− 0.5 kcal mol^−1^, 102 substitutions) within the top 5% (eight sites), 10% (16 sites) and 20% (32 sites) budgets and across *K* = 3–20 (Fig. 5d and Supplementary Figs. 11b and 14a). Single-cell germinal-centre B-cell sequencing counts^7^ at day 15 (3,758 cells) and day 20 (4,986 cells), a week-10 (W10) clonal abundance summary (469 observed variants among 159 × 19 = 3,021 possible amino-acid substitutions) and an LMP2A control reference were mapped to the same 159 positions. Somatic hypermutation (SHM) purifying selection across the 32 interface sites compared log_10_(SHM enrichment) at the 11 predicted anchors against remaining interface sites using two-sided Mann–Whitney *U* tests^68^ (Supplementary Fig. 11c). Enrichment of the 15 most abundant W10 substitutions (12 sites, four falling inside the seven frustrated sites) was evaluated relative to all possible substitutions ((4/15) / (133/3,021) = 6.1-fold) and relative to variants observed at W10 ((4/15) / (35/469) = 3.6-fold; Fig. 5e and Supplementary Fig. 11d).

For *de novo* miniprotein library design across six target complexes from Cao et al.^34^ (EGFRn, FGFR2, IL-7Rα, InsulinR, TrkA and VirB8), 5 × 10 ns wild-type simulations were scored with the frozen zero-parameter SOLARIS scanner across 328 scanned positions and restricted strictly to the 303 high-confidence yeast-titration WT → Ala positions passing quality and avidity-concordance filters (253 two-sided bounded sites plus 50 weak-binding right-censored sites; 89 experimental anchors defined by ΔΔ*G*_exp_ > 1.0 kcal mol^−1^ or weak-binding censoring). At matched per-target selection budgets from 5% to 25% (allocations rounded to the nearest integer per target; 16, 32, 45, 60 and 75 pooled protected sites from 303 positions, and 36 pooled mutation-set sites at the 20% budget from 180 interface positions within 8 Å of the target), protected sets selected each target’s highest-scoring sites whereas interface mutation sets selected each target’s lowest-scoring ≤8 Å sites (Fig. 5g). Sensitivity checks varied the experimental anchor threshold (0.5–2.0 kcal mol^−1^), censoring rules (excluding 26 censored observations with indeterminate lower bounds or restricting to 253 bounded sites) and raw score cutoffs (0.5–6.0; Supplementary Figs. 12 and 14b,c,e–h).

### Cross-target *de novo* binder triage

Ninety-two *de novo* protein binder designs pre-filtered by AlphaFold geometry and experimentally assayed by surface plasmon resonance (SPR) or biolayer interferometry (BLI) were partitioned by target into a Stage 1 calibration cohort (*n* = 25, seven binders: 16 CD45 and nine IFNAR2 designs from BindCraft)^8^ and a disjoint five-target Stage 2 holdout cohort (*n* = 67, 26 binders = 38.8%: 20 PD-1, 10 Sas6, 10 DerF7 and seven BetV1 designs from BindCraft, plus 20 EGFR designs from the second round of the Adaptyv Bio benchmark).^35^ All 92 complexes were folded with template-free AlphaFold 3^2^ (seed = 1, empty template lists, supplying AF3 ipTM and AF3 −iPAE) and simulated with 5 × 10 ns explicit-solvent wild-type MD scored by the frozen zero-parameter SOLARIS scanner. Positive interfacial anchor density *ρ*_anchor_ was defined as the sum of positive SOLARIS ΔΔ*G* values across interface positions (≤6 Å) divided by separated-chain buried interface area (ΔSASA / 1,000 Å^2^, floored at 250 Å^2^). Using Stage 1 mean and population standard deviation (*µ*_ρ_ = 15.295 and σ_*ρ*_ = 3.402 kcal mol^−1^ per 1,000 Å^2^;

*µ*_*S*_ = −1.995 and σ_*S*_ = 0.279 Å for *S* = −iRMSD_2–10 ns_) with zero regression weights, three equal-weight standardised composites were compared on Stage 1, locking:

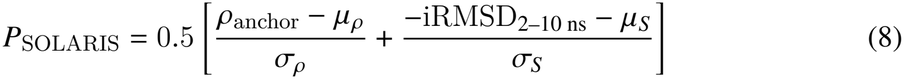

for retrospective cross-target ranking of all 67 Stage 2 holdout designs alongside nine whole-complex comparators: PyRosetta (ref2015) FastRelax −Δ*G*/ΔSASA, EvoEF2 −Δ*G*, AF3 −iPAE, AF3 ipTM, ESM-IF1, ESM-2, ESM-1v, MINT and ProteinMPNN (Fig. 5h,i and Supplementary Figs. 13 and 14d).

### Statistical analysis and reproducibility

All statistical tests were two-sided. Paired complex-level RMSE differences across the 41 R2 complexes were evaluated using two-sided Wilcoxon signed-rank tests^69^ (Fig. 2b). On R3 (123 sites), site-level paired absolute errors between SOLARIS and each of the three alchemical protocols (AMBER TI, 10-ns FEP+ and 100-ns FEP+) were compared by two-sided Wilcoxon signed-rank tests adjusted for multiplicity via the Holm–Bonferroni method,^70^ supplemented by 10,000-resample paired percentile bootstrap 95% confidence intervals^71^ and an exact 2^6^ = 64 complex-level sign-flip permutation sensitivity analysis summing signed ranks within each of the six complexes (Fig. 3a and Supplementary Fig. 5a,j). Within-complex Pearson and Spearman correlations were weighted by the number of evaluated substitutions per complex for complexes with at least three sites and non-zero variance. Exact areas under the receiver operating characteristic curve (AUROC) were computed from the Mann–Whitney *U* statistic assigning 0.5 weight to ties. Percentage-based selection budgets (5%–30%) rounded per-assay or per-target allocations to the nearest integer (retaining supplied ranking order at boundary ties). Enrichment of measured binders in the 67-design holdout cohort was evaluated at each selection budget (10% [*n* = 7], 15% [*n* = 10], 20% [*n* = 13] and 30% [*n* = 20]) using two-sided Fisher’s exact tests comparing selected versus remaining designs (reported as unadjusted exploratory *P* values in Fig. 5i and Supplementary Fig. 14d).

## Data availability

All crystal and cryo-EM coordinates analysed in this study are publicly available from the Protein Data Bank^72^ (52 distinct PDB entries listed in Source Data, including 9ODB, 6X18, 1BRS, 6EPL, 1DVF, 1IAR, 1JRH, 1KTZ, 1OGA and 1VFB). Published benchmark data were obtained from SKEMPI v2.0,^10^ the GLP-1 competition assays,^26^ the FEP+ benchmark,^16^ the RBD–ACE2 and KRAS scans,^6,32^ the CL21–IgY deep mutational scan and germinal-centre sequencing study,^7^ the miniprotein study of Cao et al.,^34^ BindCraft^8^ and the second Adaptyv Bio EGFR binder competition.^35^ Source data underlying Figs. 1–5 and Supplementary Figs. 1–14 are provided with this paper (for RBD–ACE2 [PDB 6M0J], only aggregate summary metrics are distributed in accordance with biosecurity policy).

## Code availability

The frozen zero-parameter SOLARIS physical engine (Numba-accelerated generalised Born, dipolar–ionic screening and windowed interaction-entropy kernels), AMBER26 HREX-TI/MBAR processing scripts, baseline evaluation wrappers and figure reproduction scripts—together with SHA-256 parity certificates—will be released on GitHub and archived on Zenodo upon publication.

## Acknowledgements

We thank NYU Shanghai High-Performance Computing and the ECNU Multifunctional Platform for Innovation (001) for computational support. Wei Xia thanks Professors Yingkai Zhang, Li Li and Kent Kirshenbaum for their guidance.

## Author contributions

Wei Xia and Yuzhi Xu contributed equally to this work.

## Additional information

**Supplementary information** includes Supplementary Figs. 1–14.

